# Does curation matter? An scalable path to FAIR Data, an example from SPARC.science

**DOI:** 10.64898/2026.12.13.773728

**Authors:** Anna Pilko, Thomas H Gillespie, Zander Baker, Jyl Boline, Anita Bandrowski

## Abstract

Public sharing of FAIR research data is increasingly mandated by funding agencies, yet there is little help provided to researchers generating data in complying with core FAIR requirements and established community standards. Structuring data can be time-consuming and confusing to scientists who are not experts in structuring data. Curators and computational tools can close this gap, helping data authors align data to standards. SPARC is a data peripheral nervous system to organ data repository that hosts semi-automatically curated multi-modal datasets, organized according to a common file naming convention and folder structure (SPARC-SDS). The process of publishing a dataset in SPARC is similar to submitting a paper to be published in a peer reviewed journal, the curators and the automated pipeline, named sparcur, produces a set of errors of various types that can be fixed by curators for simple things such as file organization or authors when an expected file is missing or metadata can’t be interpreted. We analyzed these error logs to provide insight into the impact of curators in the SPARC project. Here we analyzed 492 SPARC datasets (333 published, 159 unpublished), measuring the percentage of abandoned datasets, time-to-publication; metadata completeness at submission versus publication. We attempted to measure curator effort, drawn from platform event logs where we counted the number of dataset “touches”. For one year we also tracked email communications because while dataset operations are relatively quick, the communication with investigators seems to be a major bottleneck in the speed of publication. In our analysis, the first year that curators worked on the SPARC project, 2021, the time from submission to publication was 254 days, but in 2025 the average time to publication was 71 days. At the same time from 2021 to 2025 abandonment of datasets at the submission-to-publication step plummeted from about 47% to 0% of datasets. Notably, all metrics improved in spite of the standards themselves growing more demanding and the number of checks increasing; semi-automated curation and better author communication strategy absorbed rising requirements. Human–machine curation may therefore be a scalable path to FAIR data: faster publication without loss of completeness or rigor, even as standards grow more demanding.

## Introduction

SPARC.science is an open, specialist data repository (Marroquin et al 2024; Bandrowski et al, 2021; Osanlouy et al, 2021) that houses data covering the peripheral nervous system and its end organ - CNS interactions. SPARC is similar to a generalist repository in that it takes datasets of many types from imaging to electrophysiology and immunochemistry. It is also similar to a journal in that curators serve in the role of reviewers and publishers of data. Data on SPARC has been reviewed and passed validation. Datasets in SPARC include single microscopic image stacks that can be terabytes in size, while others include tens of thousands of individual electrophysiology files, leading to difficulties in organizing diverse datasets, but to alleviate this the SPARC consortium has created, and curators enforce, a standard data format based on BIDs, the Brain Imaging Data Structure, called the SPARC Data Structure, SDS. The SDS is based on subject-level folders that contain an arbitrary number of files for the subject, a set of standard metadata files (describing subjects and samples), and a manifest file that describes the dataset structure and linked protocols. In 2019 SPARC employed two data curators to improve data submission quality along with a developer team to automate tasks where it made sense to do so. By 2021 we had implemented the Sparcur pipeline and curators had worked with teams of investigators to understand their data. In addition to enforcing the SDS, curators apply ontology-backed annotations to assist in search. Anatomical structures are assigned from the UBERON cross-species anatomical ontology, species from NCBI Taxonomy, and experimental approaches and techniques from a controlled SPARC vocabulary, with multiple terms per dataset as appropriate. The standard is now in its third iteration and is described both by significant documentation (Bandrowski et al, 2021; Fig 1) and has been endorsed by the International Neuroinformatics Coordinating Facility (https://www.incf.org/sparc-data-structure).

**Fig 1.**
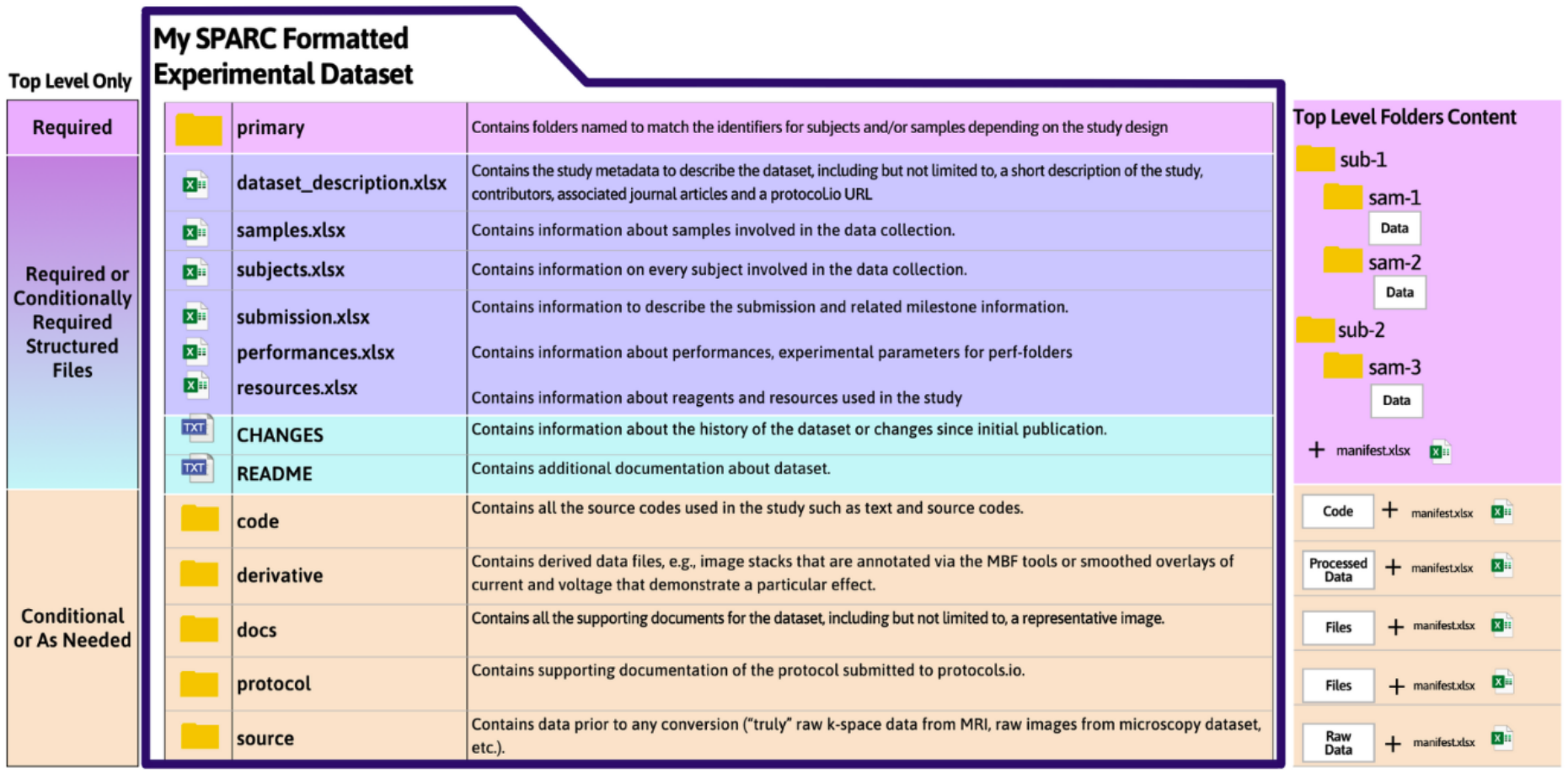
The SPARC data structure, a set of metadata files and organized folders that contain individual SPARC datasets.

Each of 452 published datasets carries a registered DOI and a persistent portal landing page presenting a structured metadata package built on top of SDS templates. Linked protocols are required for all experimental datasets and are displayed along with any associated manuscripts on the landing page, so the dataset description includes structured metadata, free text metadata, standard DataCite metadata (title, authors, abstract), but also the protocols that produced the data and the paper that interprets it.

Computational tools have increasingly supported curators across biomedical data pipelines. SPARC has funded several tools that perform an analogous function for structured submission. In addition to the Pennsive (back end submission system), the SODA tool (Marroquin et al., 2024) helps authors to both more easily structure data into the SDS and interface with Pennsieve. A validation engine, Sparcur, then performs entity- and relationship-level checks on structured metadata through a rule-based approach, acting as an automated error checker that enables curators to quickly identify errors in metadata files, missing files and fields, and disordered files, surfacing each as a typed, machine-readable error to resolve. Because these checks are deterministic, they are reproducible and auditable, and the typed error codes (e.g., author names don’t match or an expected file is missing) they emit are what make the present analysis of dataset errors possible. Additionally, the curation team has used large language models to quickly assess the integrity of the metadata and has developed a set of “skills” for the CLAUDE algorithm (Anthropic, 2025), rule-based validation thus handles the structured, schema-checkable layer, while the language models address the judgment-laden assessment that fixed rules cannot express. It should be noted that LLMs are applied only to the handful of metadata files and targeted checks rather than to whole datasets due to cost considerations and the Sparcur code which handles file structures.

In this study, we utilize the error logs and other material generated during the SPARC data publication workflow to quantify the impact of curation on the quality and the FAIR-ness of the deposited data in the SPARC repository. We examine the effect of human curation on publication outcomes and metadata completeness, and characterize the errors that the pipeline detects, how often they occur, and which require human rather than automated resolution. We hypothesize that the curators improve metadata, but we had no a priori understanding of their other benefits.

## Methods

### Data repository and curation pipeline

SPARC datasets are deposited onto the Pennsieve platform (Goldblum et al., 2025), which provides storage, workspace management, DOI minting via DataCite (RRID:SCR_004139), and a publication workflow and are accessed via the SPARC Portal. SPARC datasets follow a BIDs-like file standard, the SPARC Data Structure (SDS, Fig 1; RRID:SCR_027028).

#### Curation-Human-Factors

The curation team was added to the SPARC project in 2019, and for roughly a year the team worked with investigators to understand the data, write the first iteration of the SDS, and began to work with datasets that were at that point being deposited onto the Pennsive platform. Curators started to meet with investigators during “office hours” to walk them through the process of data submission and next steps in 2021 and have continued to hold weekly office hours. Curators also track as of 2025 email interactions to attempt to quantify the types of emails that are causing delays in publication.

#### Current Investigator Workflow

Datasets are prepared and uploaded by investigators through one of three entry points: SODA submission tool (RRID:SCR_018996, most useful when investigators must organize a large number of files), direct upload of individual files through the Pennsieve web application (most useful for smaller datasets), or programmatic upload via the Python client- developed by the Pennsieve agent (most useful for large, well organized datasets already housed in databases). The investigator flags datasets that are ready to be reviewed by curators by hitting the “review-for-publication” button, which triggers the curators to start reviewing the dataset.

#### Machine-Factors

Curation built a validation pipeline, Sparcur, that interfaces with Pennsieve and supports the curation of datasets. The SPARC data submission workflow is schematized in Fig 2. Once submitted for curation review each dataset is then validated for structure, metadata completeness, and file-provenance consistency before publication. Each upload generates platform event logs, and each validation run produces error logs and exports, which together are primary sources for this analysis. To improve interpretability, we chose to analyze the first error log (point where the investigator completes uploading data and asks curators for publication review) and the publication step error log (the last step after curation review is complete) to measure the work that curators do and the impact of curation on measurable data and metadata quality metrics. Data harvested includes curation exports and paired Pennsieve event logs spanning Feb 2021 through Feb 2026 for the SPARC data project. However, there are some discrepancies between the logs on Pennsive and the Sparcur pipeline and we chose to use a fiscal year February to February year making accounting for all datasets difficult in the relatively large and unruly log files. Therefore, we listed all datasets in a single spreadsheet file that were included or excluded from the current analysis, Supplement A which contains columns with the title and DOI of the datasets, the submission and publication dates that were used in the analysis, and dataset type. The raw log files and files from Sparcur curation exports (curation-export.json) raw files are included in supplement B and C; and the pipeline’s JSON-schema validation outputs (error reports; raw files are included in supplement D.

**Fig 2.**
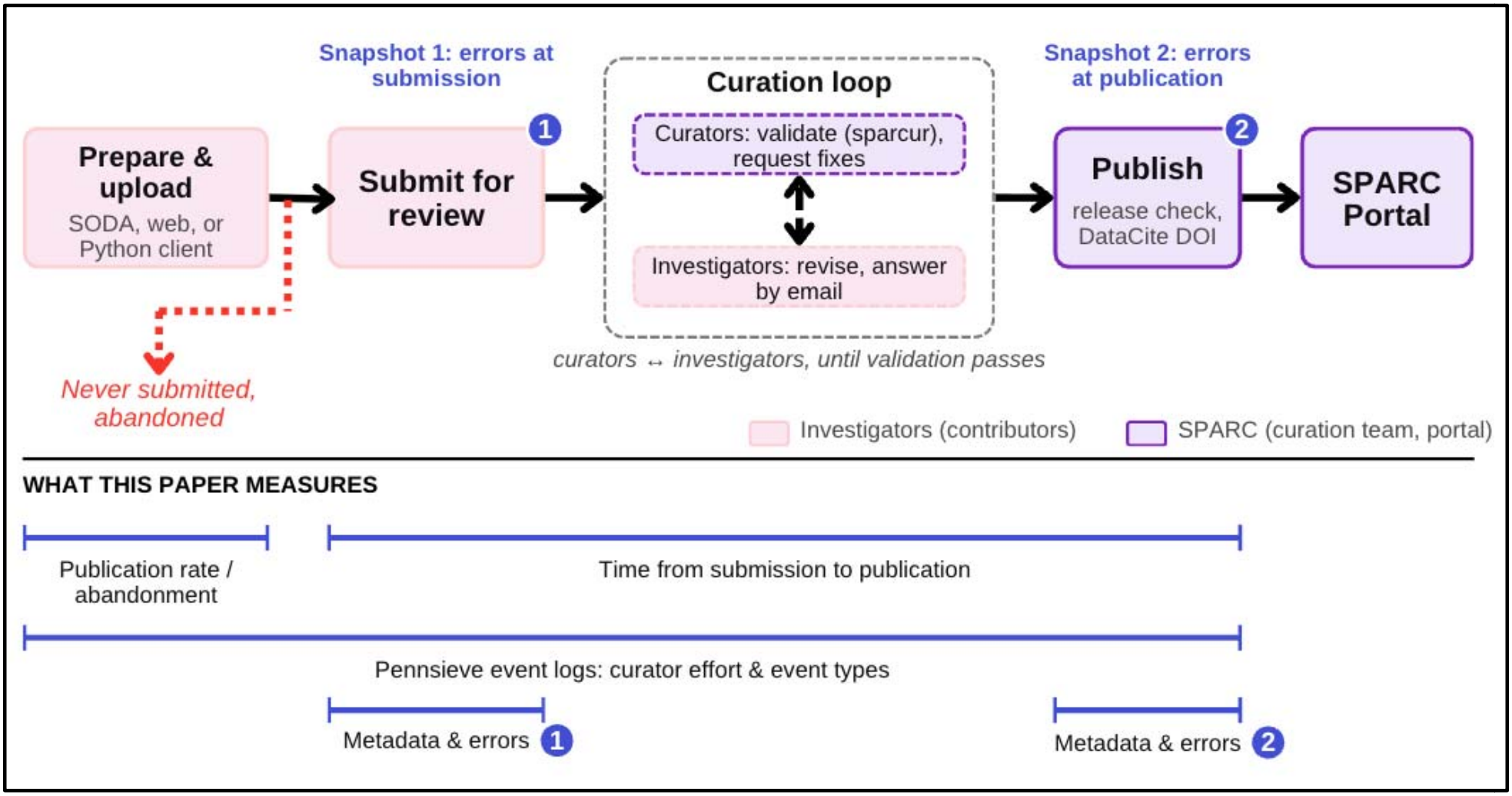
Overview of SPARC Curation process. Pink = steps taken by investigators (contributors), Purple = steps taken by Curation team. The Curation loop passes back and forth between the investigators and curators until the dataset passes validation. Blue = what is measured and where: abandonment, time from submission to publication, Pennsieve event logs, and two error snapshots 1) initial errors at submission and 2) errors at publication.

### Dataset selection

The list of all datasets used in this analysis is listed in supplemental <u>table A</u>. After analyzing the publication success (Fig 3) the rest of the analysis was restricted to datasets handled by the single-dataset (sparcur) pipeline, from February 1, 2022 through February 1, 2026 (4 years).

**Fig 3.**
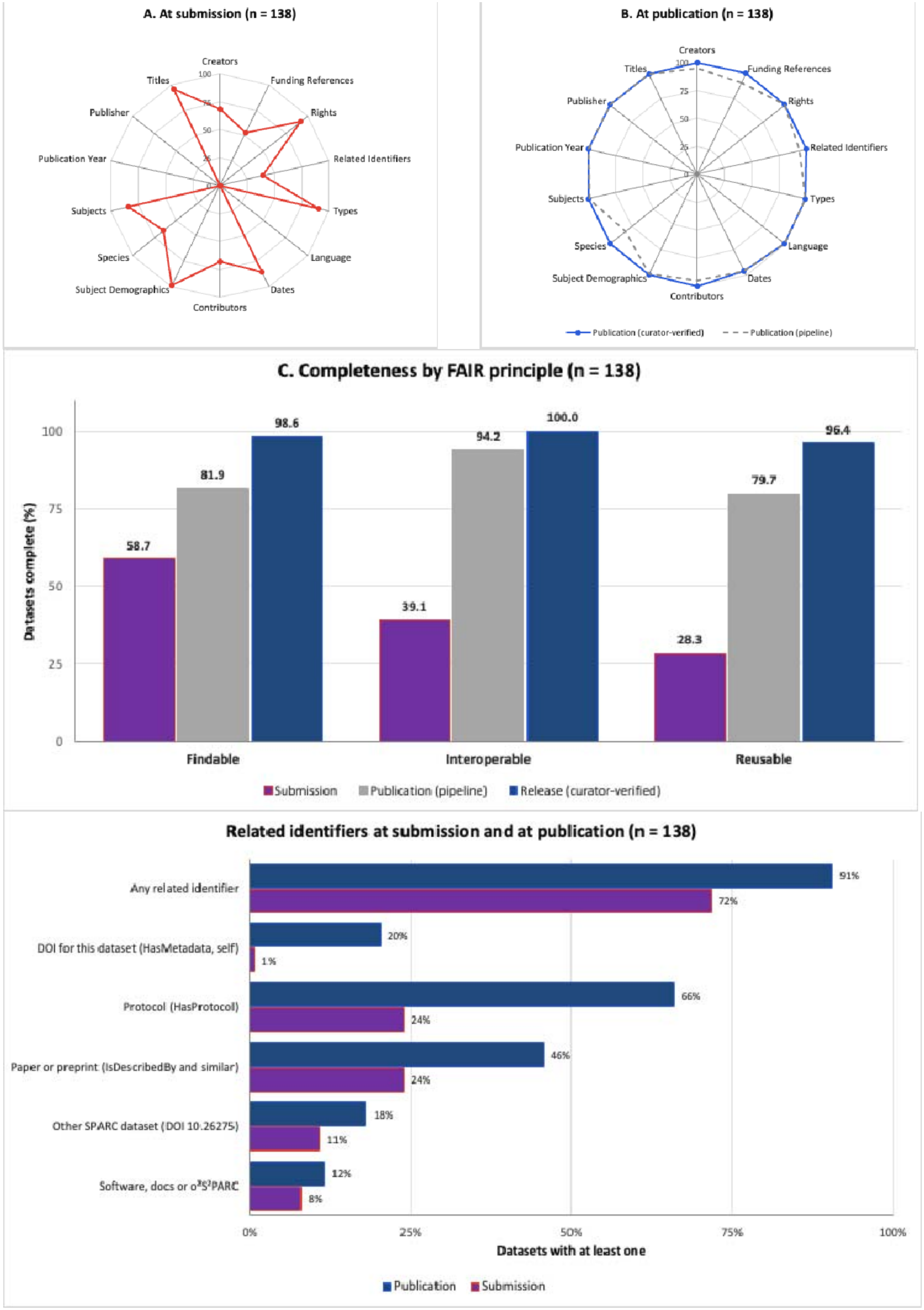
Metadata quality of SPARC datasets measured at different stages of dataset workflow. A& B. Datasets submitted to the Pennsive repository usually lack some metadata, including funding references, contributors etc. At publication nearly all datasets contain relevant metadata. C. Collapses the 56 metadata elements into appropriate portions of FAIR (according to Haberman 2025). D. Shows typed related identifiers for 138 datasets. Note, the most critical for reuse are protocol and manuscript identifiers, while tracking of project output can be assessed by tracking grant identifiers. In all cases, curation effort improved the number of related identifiers.

Datasets were binned by publication date into “SPARC years” (a fiscal-style February–February year, reported as Year 1-4) to avoid edge-aliasing, which would otherwise average partial calendar years (2022, 2026) against full ones. All core figures use the first successful publication of each dataset as an endpoint.

#### Dataset Exclusions

We excluded test datasets (datasets not intended to be published), scaffold datasets (datasets from SPARC’s Map Core intended to be the 3D mesh that other data can be attached to) and non-SPARC project datasets (e.g., PRECISION HEAL). A curated master exclusion list is visible in supplement A. Additional structurally mandatory missing error types (e.g., organ fields which are always filled in at final publication step by curators) are flagged via an explicit `exclude` column in the error catalog.

### Error Counts

Supplemental <u>table F</u> shows all error types that are considered in the analysis. Per-dataset error counts were collapsed to presence/absence (0/1) per error type and normalized per “fiscal” year relative to the set of errors detectable at that time point, since pipeline definitions and standards evolve and may change year to year, for example the first version of SDS did not require a manifest file, but the second version requires this file. Effort and event counts were normalized per publication event. Sentinel handling was accomplished as follows, the Error-index of 9999 errors from sparcur is treated as irretrievably broken / failed dataset (e.g., missing required files such as the manifest means that the Sparcur can’t assess whether all files that are supposed to be present are present thus it gives a fail), here we reconstructed the true count of errors by walking to the nearest non-9999 export, and treating it as a distinct “complete fail” category.

Because these datasets failed validation outright, a per-error rate could not be computed for them, instead, the rate of wholly failing datasets is itself reported as a measure.

### Completeness measures

Metadata completeness was scored against a 58-element DataCite schema metric (see Haberman, 2023). To preserve comparability with the broader repository population, we retained the full 58-element denominator, scoring elements not applicable to a dataset’s type as absent rather than excluding them, matching the scoring used for the reference benchmark of 3,414 DataCite repositories and ensuring SPARC was positioned on the same scale as every other repository.

### Curation sessions

Curation sessions counts are approximated from Pennsieve events. Submission-request events, which mark the start of a dataset’s curation window in the Pennsieve event log, are recorded only from April 12, 2022; earlier curator activity cannot be tied to a curation window, so the 114 datasets submitted before that date, and 15 later datasets without curator-event data, are not shown (n = 142).

### Statistics

Descriptive statistics reported were processed with numpy v1.26.0, RRID:SCR_008633 and pandas v2.3.3, RRID:SCR_018214 and plots were generated with plotly v6.7.0, RRID:SCR_013991. The code that generated each statistic is available in supplement E.

### Data Availability

The raw data files are included as supplements to this manuscript.

A: Master list of Inclusions / Exclusions. Datasets included in the analysis (also available at https://docs.google.com/spreadsheets/d/14JIu6T271IC2KFmVg8lLvK4sT_ectyqh/edit?gid=1818527262#gid=1818527262)

B: curation-export.json

C: pipeline’s JSON-schema validation outputs

D: error reports (also available here https://docs.google.com/spreadsheets/d/1wPLjGGj8CNhQKnGN0rdYSvKvyW9H57YrkxD6ZrCYQFI/edit?usp=sharing)

E: code for all statistics used in this study

F: SPARC error map (also available here https://docs.google.com/spreadsheets/d/1ejG7wLFDG4yNBxxLFo--GR3kW_TriWWP/edit?usp=sharing&ouid=107203927182922656328&rtpof=true&sd=true)

## Results

As of August 2026, SPARC.science hosts 443 datasets and computational models; dataset sizes span seven orders of magnitude, from 13 KB to 9.7 TB. Each dataset DOI, title, authors, description, hero image, protocol, and a set of files in SDS format (Fig 1).

Published datasets cover 75 distinct nerve to organ relationships across 25 neural structures and 26 target organs. Among the organs described in dataset are most frequently the vagus nerve (124 dataset), colon (80) heart (69) stomach(62) across nine species (human 129, mouse 101, rat 96, pig 61 and some individual dataset for non standard research animals as ferrets and rabbits). Datasets are annotated with one or more experimental approaches from the controlled vocabulary list: anatomy (158), microscopy (132), physiology (116), computational modeling (101), electrophysiology (80), histology (67), and connectivity (66). Among computational datasets, users also have access to 51 published scaffolds that provide a common coordinate framework for registering data from different animals to stable coordinates, allowing cross-species comparison. SPARC.science also works with several major consortia from the NIH SPARC Program (418 datasets), Heal Re-JOIN (5), and Heal PRECISION (15).

The SPARC platform also became an open data repository in 2023 accepting contributions from the general scientific community (15 datasets). All data submitted to the SPARC Platform must adhere to the SDS standard, but Heal PRECISION and REJOIN have additional key metadata fields.

### Curators improve dataset FAIR-ness

While Gonçalves & Musen (2025) report that uncurated BioSamples repositories tend to have large inconsistencies in metadata, curators who are employed to align metadata should produce a much more consistent set of metadata. We first tested whether this was true for the SPARC repository by examining a set of FAIR metadata attributes championed by Haberman (2025) by using a set of DataCite metadata fields, e.g., titles or authors. We mapped internal fields at dataset submission to the curation workflow (a step where dataset submitters have completed work) and at publication (after curation review) to determine metadata completeness for each of 138 datasets that could be assessed in this manner. Additionally, we assessed whether datasets had associated identifiers for protocols and associated papers at submission and publication, another indicator for metadata quality.

Fig 3 shows that for this select set of datasets, curation closed most metadata gaps between submission and publication, and the largest gains were in provenance (Fig. 3). At submission, the most frequently incomplete DataCite properties were Related Identifiers (39% of datasets complete), Funding References (53%), Species (65%) and incomplete Creators/Contributors (68%). By publication, the pipeline reported 94%, 91%, 83% and 95% complete, respectively, and all four reached 100% after the curators’ release check.

We posit that for reuse of data, full protocols that are specifically related to a dataset and the publication where the data are described, matter a great deal for reuse (see also Faniel et al, 2019). Protocol and paper related identifiers therefore matter most for reuse. They record how the data were generated and what they connect to: the protocol that produced them, the paper that interprets them, and the datasets they derive from or share subjects with. We therefore plotted the related identifiers by type at submission to the curation pipelines and at publication of the dataset (Fig 3D). At submission 24% of datasets had no protocol link while 66% had a protocol link at publication. The datasets missing protocols were computational studies, therefore the protocol was largely housed in code as opposed to a narrative. Because each link is a typed relation to a persistent identifier, a published SPARC dataset can be traced back to the method that produced it and forward to the publications and datasets that use it. The errors still present at publication are on properties curators verify for every released dataset, so they are pipeline warnings rather than missing metadata. Examples are multi-part or hyphenated surnames, award numbers outside the expected NIH pattern, and species only recorded in the subjects file. It should be noted that between this data being curated and available via the SPARC repository and the corresponding record on DataCite there is an additional step and not every field is submitted to DataCite.

### Curators reduce dataset abandonment

The curation team works with investigators to ensure that datasets submitted to the portal are compliant with the SDS standard. As mentioned, over the course of the SPARC project, the standard developed 3 major versions that required more fields to be filled and data to be organized in a more robust manner in order to accommodate increasingly complex experimental types.. The team developed a protocol where they meet initially with each team of investigators to solicit data, work with the person appointed by the principal investigator as the data submitter (in some cases this is the principal investigator) and each week hold open office hours that enable the data submitters to drop in if they need help. Compliance with the SDS standard is not trivial, requiring effort to organize files and pull appropriate experimental metadata during initial submission. The work on the part of investigators includes, finding all information about samples and subjects, ensuring that investigators and team members have ORCID identifiers in the Pennsive system, and that files are well organized and with SDS 2.0 accounted for in a file manifest. However, Fig 4 shows that prior to the involvement of curators in 2019, roughly half of the datasets were abandoned, in this case the definition of abandonment is that the dataset is unpublished as of April of 2026. In contrast, all datasets submitted in 2025 and 2026 that were published prior to April of 2026. This suggests that curators have the effect of increasing the amount of submitted data that goes onto eventual publication.

**Fig 4.**
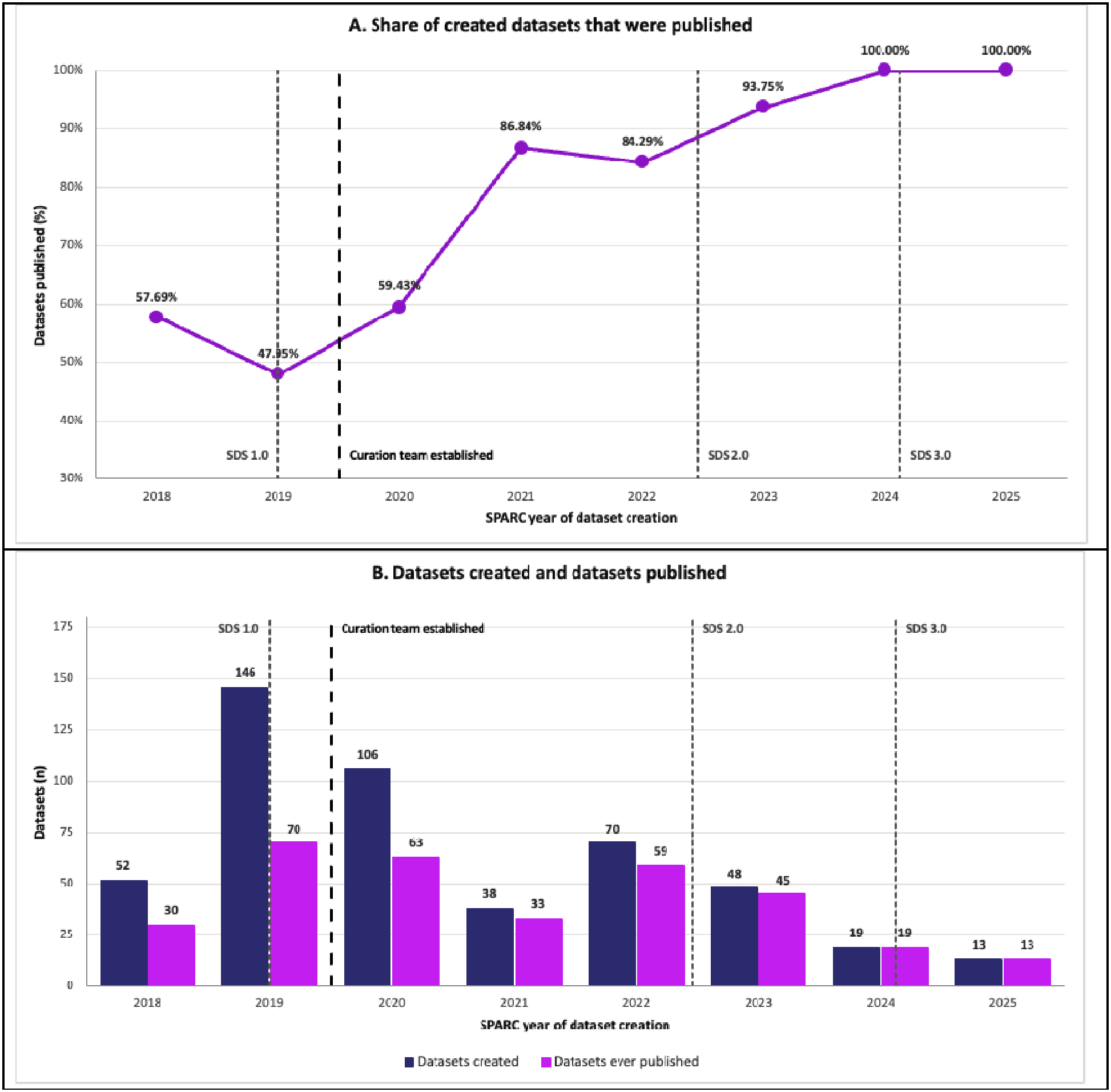
Publication outcome by dataset creation year, 2018–2025. (A) Percentage of datasets created in each SPARC year (February 1–January 31) that were published irrespective of the year in which publication occurred. Points give the observed percentage. (B) Number of datasets created in each SPARC year and the number subsequently published any year. Datasets are grouped by the SPARC year in which the dataset record was created in the SPARC Pennsieve workspace; datasets created through January 31, 2026 are included (n = 492), and publication status reflects all first-version publications recorded as of May 2026 (n = 332, 67.5%). In both panels the dashed line marks establishment of the SPARC curation team (December 2019) and dotted lines mark major releases of the SPARC Dataset Structure (SDS 1.0, Oct 2019; SDS 2.0, Jan 2023; SDS 3.0, Sept 2024).

### Curators increase the speed of dataset publication

Time from submission to publication fell from a median of 108 days (mean 254) for datasets submitted in SPARC year 2021 to a median of 48 days (mean 71) for those submitted in 2025 (Fig 5); medians for 2022–2024 ranged from 133 to 223 days. Because every submitted SPARC dataset in the cohort has been published and no submissions remain in curation, these distributions are complete for every year. Together with the rise in the share of created datasets that reach publication (Fig 3), this suggests that curation effort is associated with two improvements: fewer datasets are abandoned by their authors, and datasets are published considerably faster. Both likely reflect new tools developed to support curation and the personal touch of curators, who follow up and hold direct conversations with data submitters (note, repeat submitters are not the primary factor in speed as is seen in Fig 6).

**Fig 5.**
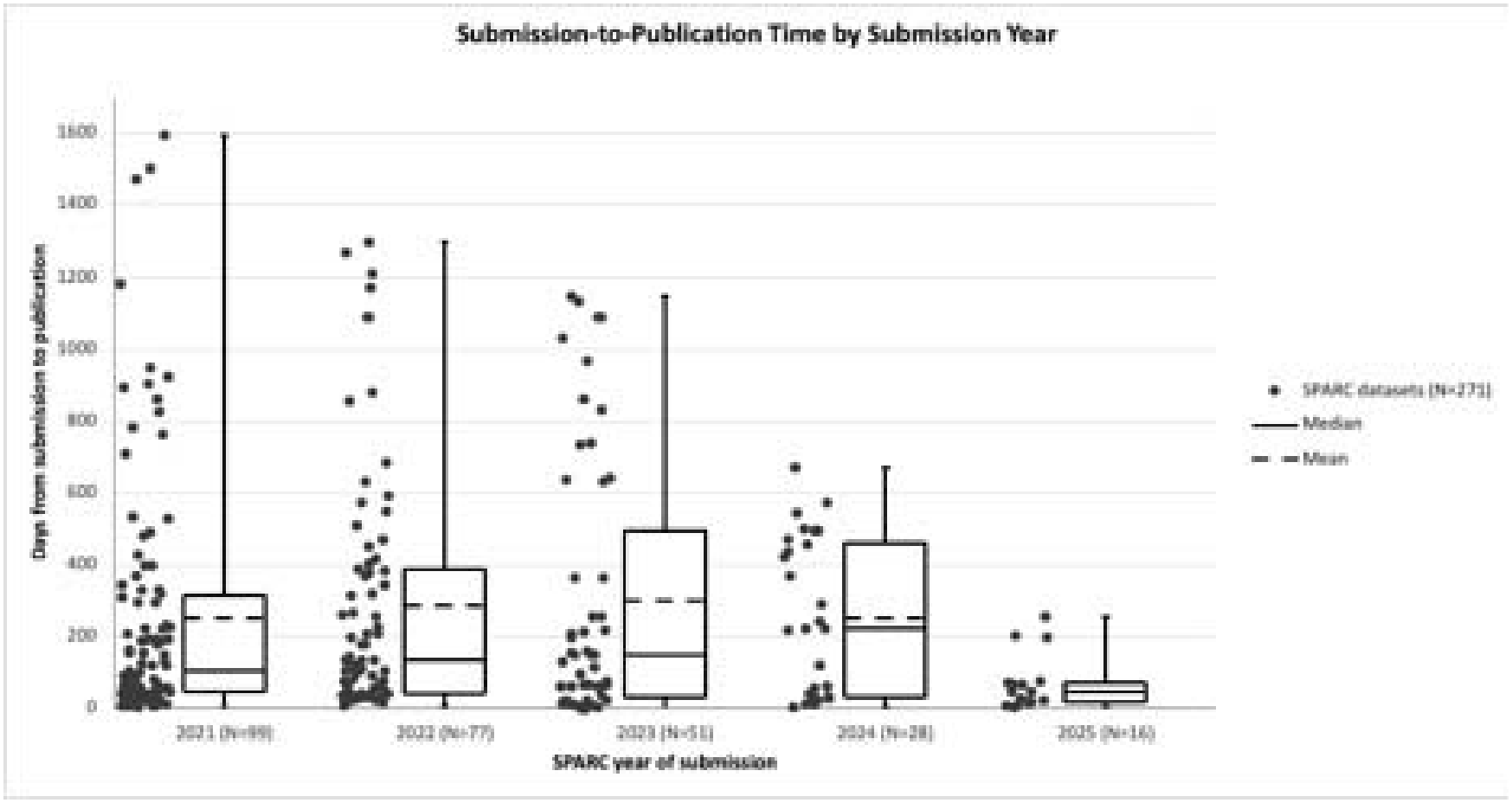
Time from submission for curation review to publication (version 1), by SPARC year of submission (2021–2025). Each dot is one dataset; boxes show the interquartile range, the solid line the median, the dashed line the mean, and whiskers the minimum and maximum. Years are SPARC years (February 1 – January 31), and n is the number of datasets submitted to be published in each year (datasets submitted to be published signal that the investigator is done with fully uploading the dataset and this analysis does not count datasets that were created and left unfinished). Submission dates are available only from SPARC year 2021 onward, when the submission-for-curation-review pipeline was introduced; for earlier datasets, Pennsieve records only the date the dataset was created, so they are not shown. Every dataset shown has been published, and no submissions remain in curation, so the distributions are complete. Datasets that were never submitted are not included. To keep inclusion and exclusion criteria simple, only datasets from a single program, SPARC, are shown.

**Fig 6.**
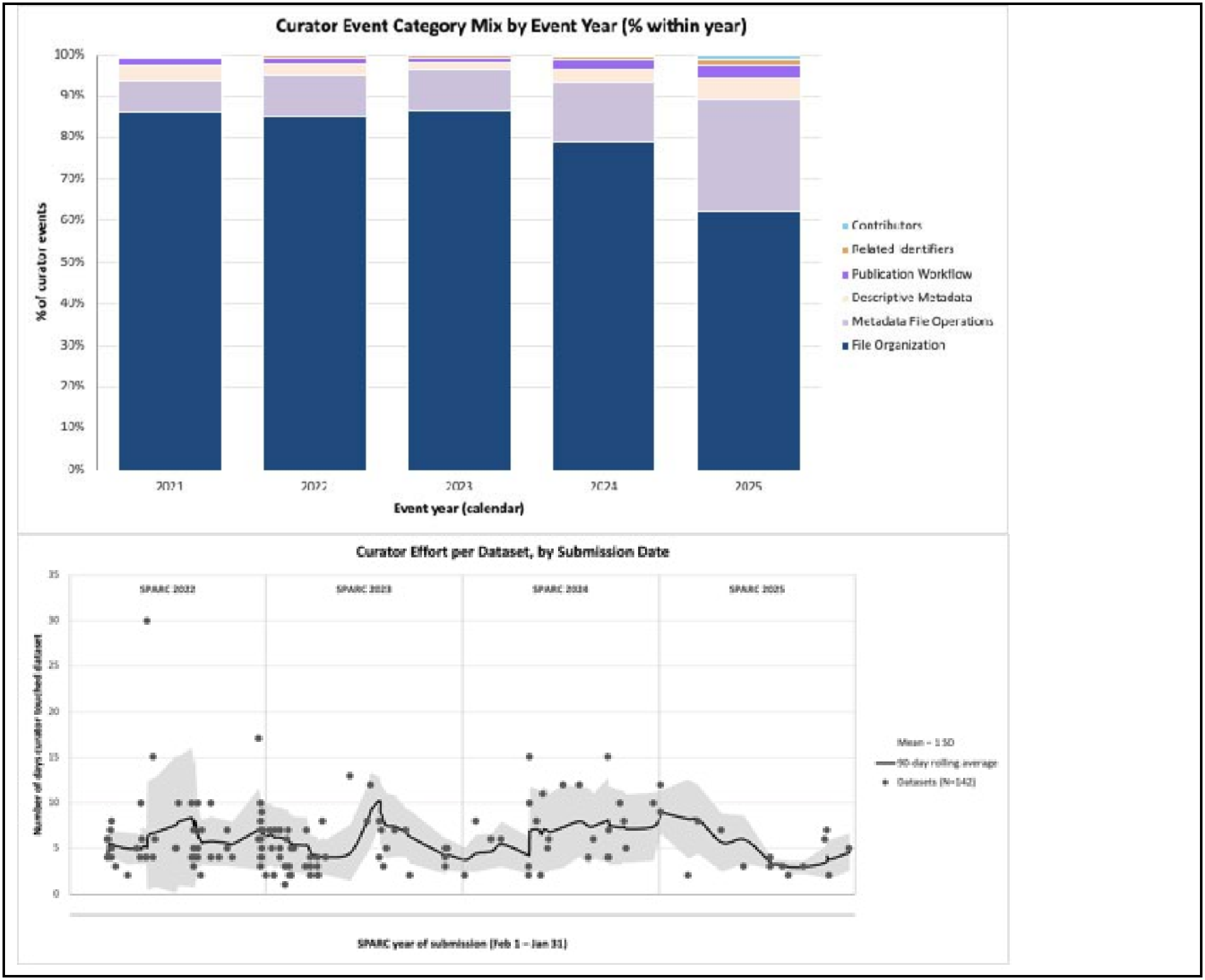
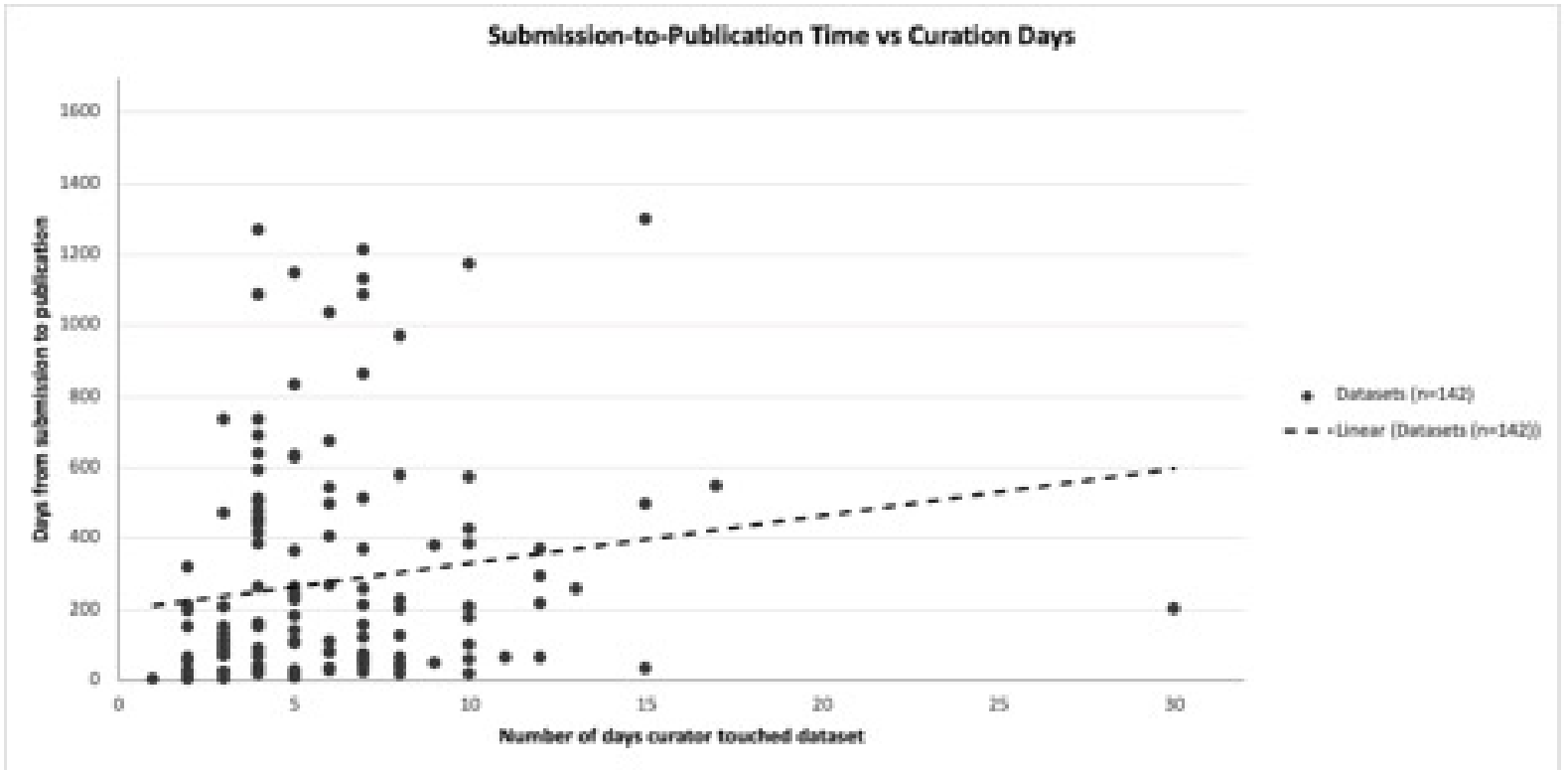
Top. The distribution of curator activity on Pennsieve by event category, 2021–2025. Percentage of curator Pennsieve events in each category per calendar year. **Middle**: Curator effort per dataset. Events come from complete curation windows. For datasets where the sparcur pipeline had been run, the data was saved and available for analysis (n=142). We plotted the number of days that a curator worked on each dataset, by submission date (SPARC years 2022–2025). Each dot is one dataset; the black line is the 90-day rolling average and the shaded band the rolling mean ±1 SD (lower edge floored at 0; SD is 0 when the window holds a single dataset). Gridlines mark SPARC-year boundaries (February 1). Curation sessions are approximated from Pennsieve events. Submission-request events, which mark the start of a dataset’s curation window in the Pennsieve event log, are recorded only from April 12, 2022; earlier curator activity cannot be tied to a curation window, so the 114 datasets submitted before that date, and 15 later datasets without curator-event data, are not shown (n = 142). **Bottom**: Relationship between curator effort and time to publication (datasets submitted in SPARC years 2022– 2025). Each dot is one dataset (n = 142; same cohort as Fig. 3). The dashed line is the least-squares linear fit (Pearson R = 0.15, R^2^ = 0.02, p = 0.07); the rank correlation is Spearman ρ = 0.28 (p = 0.0007). Curator effort explains very little of the variation in time to publication.

The Submission to Publication time analysis is limited to datasets that were submitted by SPARC-funded investigators during the first phase of the NIH SPARC program (2018 to 2026) datasets to maintain consistent inclusion criteria. Over the same period, the curation team also curated datasets for two newer consortia, RE-JOIN and PRECISION, which joined in 2023 and 2024, as well as datasets funded by a second phase of SPARC (Phase 2) and contributed by the community at large datasets, bringing the total curation load to more than 70 datasets per year. These datasets are not shown and not analyzed because their curation scope was considerably more complex and would confound the comparison. The shorter time to data publication in 2025, therefore, cannot be attributed simply to more curator time per SPARC dataset; it was achieved even as the team’s overall workload grew.

### Curators do not work more as datasets are published faster

The combination of Fig 4 and Fig 5 shows that while the time to publication is reduced, the percentage of datasets published is increased, elucidating two important impacts of curation. However, we wondered whether the curation team was spending more time with each dataset, whether the tools brought in to help investigators substantially improved dataset quality, and whether the investigators became better at submitting data. We interrogated the types of dataset errors which were more or less likely to cost curator time and effort. Fig 6 (top) shows that most curation effort is spent on reorganizing files as organization dominated curator activity (86% of events in 2021, 62% in 2025) and working on file related metadata (metadata file operations rose from 8% to 27%). Figure 6 (middle) shows that curators spend roughly the same number of days curating a dataset, while figure 6 (bottom) shows that hands-on curator time is only weakly related to time to publication (Spearman ρ = 0.28) and explains about 2% of its variance, so most of the time between submission and publication is not accounted for by curation activity. Curator effort per dataset explained little of the variation in time to publication (R^2^ = 0.02; Fig. 5).

### Repeat data submissions

The same error types as are shown in Fig 6 (top) were also considered at repeat submissions by investigators from 33 labs, each contributing several datasets (Fig 7). The relatively flat plot of the number of error types shows that there is no consistent improvement in the submission quality from one dataset to the next within the same lab. Similarly, the datasets do not seem to be of a higher quality as labs do not learn how to submit data. The most likely culprit of dataset delay is time outside of the curation workflow, i.e., waiting for investigators to respond to questions posed by curators.

**Fig 7.**
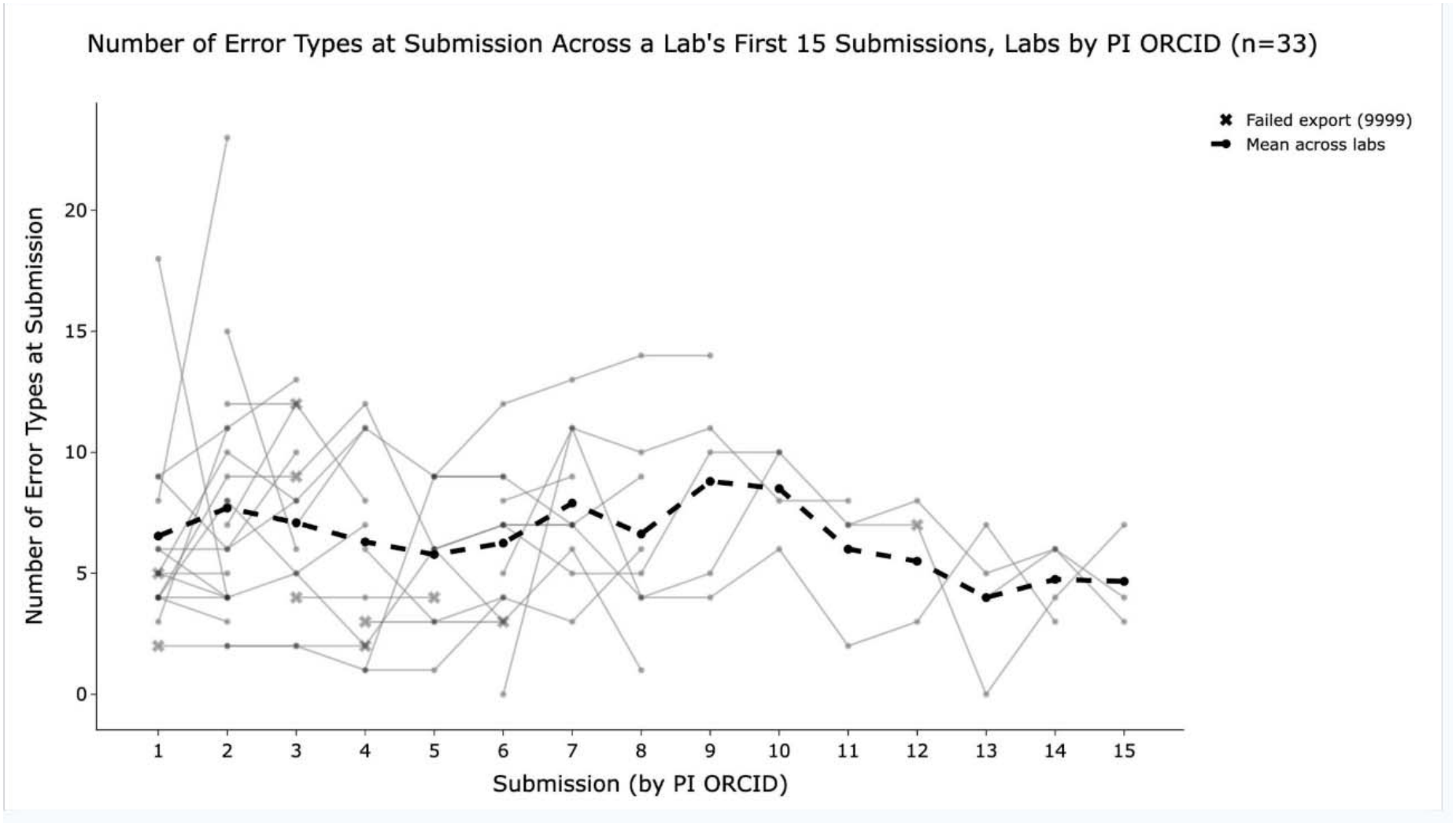
Repeated submissions: The number of error types calculated at submission of each dataset grouped by one of the 33 submitting laboratories. Each point represents a single dataset with a countable number of error types (same as the top) or an x indicates a dataset that was submitted which failed the sparcur validator (9999 errors recorded, typically indicating that key files were missing, thus could not be checked). The submitting labs do not seem to “learn” how to submit data.

## Discussion

SPARC curators do three important things: they improve metadata, they decrease the time that it takes to publish a dataset, and concurrently they increase the rate of publication of datasets. These are laudable findings showing the impact of human curators. However, we were not able to measure why this was the case. We did not find that investigators became much better over time at submitting cleaner datasets, we also did not see increases in curation effort. We suspect that our two curators are much better at their jobs, but we are unable to measure this.

One aspect that we did not measure or track over time is the interactions with investigators over email. We currently deployed Hubspot, a commercial product for companies to manage customer relationships. While we have anecdotal evidence from 2025 that this software helps to improve the curator to investigator discussions, Hubspot software is not the reason why in 2024 (before we implemented the software) that the percentage of datasets published and the amount of time spent in curation improved.

### Limitations of the study

The data we have gathered was never intended to serve as a substrate for a study and is incomplete in some places, while the largest source of variance of publication time, the back and forth over email and directly working with investigators in office hours is not easy to account for especially that we have HubSpot data only for the most recent year. The study is correlational as opposed to an interventional. Yet, we are not aware of another data repository with the types of standards and tools developed for the purposes of curation that could shed light on the process of curation. Additionally, the real test of dataset reuse is the actual reuse of the dataset. As the datasets in SPARC are relatively new and the field of peripheral neuroscience is relatively small, and DataCite is rarely aware that a dataset has been used due to problems with the current publishing workflows not being tuned to work with dataset citations, real data reuse is difficult to quantify (Haberman, 2025). We therefore used a set of proxies such as related identifiers to show dataset explainability, but these are not the same as real measured reuse.

FAIR can be assessed at two levels: compliance with FAIR principles, typically scored by automated tools, e.g., F-UJI (Devaraju, A., and Huber, R., 2020), and element completeness of the recommended metadata elements, scored against frameworks such as the MetaDIG FAIR-DataCite recommendation (Habermann 2019, 2024). Compliance tools, like F-UJI F-UJI answers “does this dataset clear FAIR thresholds,” which is coarser and, for SPARC, confounded by a landing-page rendering limitation we previously documented (the SPA/SSR issue) rather than by the curation we set out to measure. Element completeness answers “how much of the recommended metadata is present, and how much did curation add” which is the Element-completeness scoring assesses how much of the recommended metadata is actually present on a continuous scale and is therefore the appropriate instrument for measuring what curation *adds* between submission and publication, which is the question of this study. We chose the latter for that reason. A practical consideration reinforced the choice: automated FAIR assessors that harvest metadata by dereferencing a dataset’s landing page are currently limited for SPARC, because the SPARC Portal is a single-page application that does not expose server-side metadata. Under these conditions, such tools can only score the minted DataCite record rather than the full curated dataset and thus underrepresent the curation we set out to quantify. We therefore scored completeness directly on the metadata, while noting that F-UJI remains a valuable *complementary* external check: run over published DOIs, it would provide an independent, community-standard FAIR assessment, and improving the Portal’s server-side rendering of metadata — which we identify as a priority for future work — would make those scores substantially more informative.

